# The bovine blood epigenome provides complementary information to the genome for predicting complex traits

**DOI:** 10.64898/2026.12.16.774480

**Authors:** Marie-Pierre Sanchez, Florian Besnard, Valentin Costes, Corentin Fouéré, Beatriz Castro Dias Cuyabano, Clotilde Patry, Chrystelle Le Danvic, Gabriel Costa Monteiro Moreira, Alexandre Asset, Mekki Boussaha, Gilles Foucras, Sébastien Fritz, Hélène Kiefer, Didier Boichard

## Abstract

**Background:** DNA methylation is an important layer of biological regulation that may contribute to phenotypic variation beyond genetic differences. However, its contribution to complex traits and potential value as a complementary source of information for prediction remain poorly characterized in livestock. This study investigated the contribution of blood DNA methylation in explaining phenotypic variability and in predicting economically important traits in Holstein dairy cattle, and its added value beyond genomic information.

**Results:** Blood DNA methylation was measured with the RUMIGEN EpiChip for 4,484 Holstein cows, all genotyped and phenotyped for 35 traits related to milk production, fertility, udder health, type traits, and functional longevity. Bayesian RKHS models were used to partition phenotypic variance and evaluate prediction accuracy using genomic and methylation similarity matrices. A Bayesian variable selection model was further used to identify individual genomic and methylation markers with high posterior inclusion probabilities. When genomic and methylation information were jointly modelled, methylation profiles accounted on average for 10.1% of phenotypic variance (5.8% to 16.1% across traits), with its contribution generally higher for milk yields, fertility, and type traits. The proportion of phenotypic variance associated with methylation was substantially higher when this component was modelled alone, than with the full model for all traits, suggesting that part of the information captured by methylation profiles was shared with genomic information. The extent of this overlap was highly trait-dependent. Adding methylation information improved prediction accuracy for 19 of the 35 traits, with the largest improvements observed for several type traits and cow non-return rate. The number of informative methylation markers was not consistently associated with the additional percentage of variance provided by methylation. Several genomic regions contained both associated genetic and methylation markers and overlapped previously reported QTL for production and fertility traits.

**Conclusions:** Blood DNA methylation captures a measurable and trait-dependent component of phenotypic variation in dairy cattle. Although part of this information overlaps with genomic variation, methylation profiles can provide additional predictive information for specific traits. Further studies are needed to determine whether stable and heritable methylation features can improve the prediction of genetic merit and ultimately contribute to genomic selection.

## Background

Over the last two decades, genomic selection has revolutionized dairy cattle breeding by enabling accurate prediction of breeding values early in life, thereby accelerating genetic gain and improving the efficiency of selection programs (Meuwissen et al. 2001; Hayes et al. 2009; Vanraden 2020). The widespread use of dense SNP genotyping and genomic prediction methods has substantially increased the reliability of selection, particularly for traits that are difficult or expensive to measure. Nevertheless, despite these advances, genomic information alone does not fully explain the observed variability of complex phenotypes. Many economically important traits, including production efficiency, fertility, and health, are influenced by a combination of genetic, environmental, and physiological factors whose interactions remain only partially understood.

These limitations have stimulated growing interest in the integration of additional omics layers into prediction models. Transcriptomic, metabolomic, proteomic, and epigenomic data have all been proposed as complementary sources of information capable of capturing biological processes that lie between genotype and phenotype (Suravajhala et al. 2016).

In livestock species, the use of omics data for genomic prediction followed two distinct but complementary directions. A first strategy relies on expression quantitative trait loci (eQTL), splicing QTL (sQTL), methylation QTL (meQTL), or other regulatory QTL identified from transcriptomic or epigenomic datasets to better characterize the molecular basis of complex traits. These regulatory variants are typically used to refine genomic prediction models by defining functionally informed variant sets, improving the biological relevance of SNP effects and enabling more accurate partitioning of genetic variance across functional categories. Such approaches have been widely applied in cattle using large-scale transcriptomic resources and multi-tissue regulatory maps, where colocalization between GWAS signals and eQTL/sQTL has been used to prioritize candidate causal variants for genomic evaluation (Van Den Berg et al. 2019; Xiang et al. 2021, 2023; S. Liu et al. 2022).

In contrast, a second strategy consists in the direct integration of omics data into prediction models as additional predictive layers alongside genomic information, allowing phenotypic variance to be partitioned into components associated with distinct molecular layers. Multi-kernel and RKHS-based approaches provide a flexible statistical framework for genomic prediction based on the use of similarity matrices derived from molecular markers (Gustavo De Los Campos et al. 2010). This framework can be extended to jointly model multiple omics layers through the construction of additional similarity matrices; and a proof-of-concept study has shown that incorporating transcriptomic information can improve prediction accuracy in cattle (Liang et al. 2022). However, the application of such approaches remains limited by the availability of large-scale molecular datasets, tissue specificity, and population size constraints. Among the different omics layers, epigenetic information is of particular interest because it reflects both inherited and acquired sources of biological variation and may therefore capture signals that are not fully represented by DNA sequence polymorphisms alone. Among epigenetic mechanisms, DNA methylation is the most extensively characterized and is known to play a key role in regulating gene expression, genome stability, and cellular differentiation (Jones 2012). Unlike genomic variation, which is stable across tissues and largely invariant over an individual’s lifetime, DNA methylation is dynamic, tissue-specific, and sensitive to developmental stage, environmental exposures, and physiological state (Feil et Fraga 2012). These characteristics have prompted growing interest in DNA methylation as a predictive biomarker. In humans, epigenetic biomarkers have shown promise for predicting complex phenotypes and disease risk, often providing complementary information to genetic predictors (McCartney et al. 2018; TaRGET II Consortium et al. 2018).

In livestock species, and particularly in dairy cattle, several studies have identified associations between DNA methylation and traits of economic importance, including milk production, fertility, health status, feed efficiency, and adaptation to environmental challenges (Ibeagha-Awemu et Zhao 2015; M. Wang et Ibeagha-Awemu 2021). Recent advances in the functional annotation of livestock genomes, particularly through the Functional Annotation of Animal Genomes (FAANG) initiative, have considerably improved our understanding of regulatory elements and epigenetic landscapes in cattle, thereby facilitating the interpretation of DNA methylation variation and its relationship with complex traits (Giuffra et al. 2019; Clark et al. 2020). However, most studies have either relied on a limited number of animals or, when investigating epigenetic effects, particularly DNA methylation, have used whole-genome bisulfite sequencing or reduced-representation bisulfite sequencing approaches, which remain expensive and difficult to implement on the thousands of animals required for routine genetic evaluation. Consequently, despite the growing body of evidence linking DNA methylation to economically important traits, its practical value for improving phenotype prediction beyond genomic information has not yet been evaluated in large cattle populations representative of routine breeding programs. Whether DNA methylation captures biological information that is complementary to, rather than already explained by, genomic variation therefore remains largely unknown.

To address this limitation, the RUMIGEN consortium developed a targeted DNA methylation array, the RUMIGEN EpiChip, specifically designed to interrogate regulatory regions and methylation sites relevant to dairy cattle biology and performance (Costes et al., in press). By providing a standardized, high-throughput, accurate, and cost-effective platform, the EpiChip makes it possible to evaluate the contribution of methylation information in large cattle populations.

The objective of this study was to evaluate whether DNA methylation profiles generated with the RUMIGEN EpiChip improve the prediction accuracy of economically important traits beyond that achieved using genomic information alone in a population of 4,484 Holstein cows. We further quantified the relative contributions of genomic and methylation information to phenotypic variance in order to assess their complementarity for complex trait prediction.

## Methods

### Methylation, phenotypic, and genotypic data

Blood samples were collected in 2023 and 2024 in EDTA-coated vacutainer tubes from 4,484 Holstein cows born between 2008 and 2023 and stored at -20 °C until DNA extraction. At the time of sampling, female animals ranged in age from 25 days to 14.6 years (mean = 4 years), thereby covering a wide range of physiological and production stages (Figure 1).

**Figure 1.**
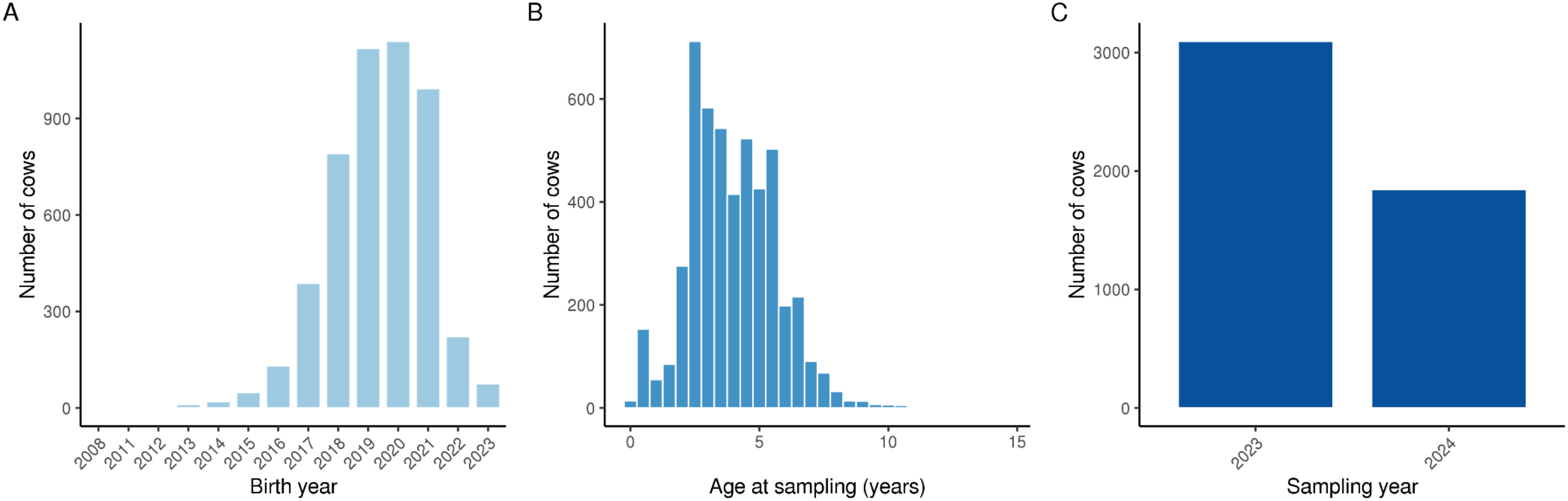
Description of the studied population. (A) Distribution of cow birth years. (B) Distribution of cow age at sampling. (C) Distribution of sampling years. A total of 4,484 Holstein cows were included in the study.

DNA methylation profiling was performed using the RUMIGEN EpiChip (Illumina, San Diego, US), a targeted methylation array developed within the H2020 RUMIGEN project to characterize DNA methylation at genomic regions relevant to economically important traits in dairy cattle (Costes et al. 2027). The array allows the analysis for 43,317 CpGs distributed across the bovine genome, chosen because previously found associated with health status, physiological stage, fertility, and environmental challenges and selected from functional genomics resources. DNA extraction, bisulfite conversion and epigenotyping was performed by GD Biotech genotyping facility (France) as described in Costes et al. (In press).

Following array scanning and fluorescence detection, raw intensity data (.idat files) were processed using the R package SeSAMe (Zhou et al. 2018). Preprocessing was performed using the openSesame() function with the prep argument set to “QCDPB”. Following preprocessing, fluorescence intensity measurements were converted into β-values, which represent the proportion of methylated DNA at each CpG site.

Quality control was applied to remove low-information methylation marks. Marks with more than 20% missing observations or exhibiting a standard deviation of methylation rates below 1% were filtered out. Following quality control, 39,166 methylation marks were retained for subsequent analyses. Missing methylation values for retained marks were subsequently replaced by the mean adjusted methylation rate of the corresponding marks, resulting in a complete methylation matrix for all animals.

β-values were adjusted for blood cell composition by including estimated proportions of monocytes, lymphocytes, and neutrophils as covariates. Blood cell-type proportions were inferred from the DNA methylation data using a methylation-based deconvolution procedure and subsequently included in the analyses to account for cellular heterogeneity among samples. In addition, age at sampling was included as a covariate and chip position on the slide, slide ID, and experimental batch were included as random effects to account for technical variation associated with sample processing and experimental batches.

Phenotypic data consisted of yield deviations (YD) routinely computed within the French national genetic evaluation system for the Holstein breed (https://geneval.fr/indexations-races-bovines/). Yield deviations are individual performance records adjusted for systematic environmental effects and are commonly used as phenotypes in genomic analyses. The dataset included 35 traits related to milk production and composition, udder health, fertility, type traits, and longevity. For each trait, analyses were restricted to cows with available YD, resulting in 1,896 to 4,271 cows depending on the trait (Table 1). At the date of YD calculation (January 2026), these cows, if still alive, would be 6.1 ± 1.6 years old on average (range: 2.2–17.2 years).

**Table 1.**
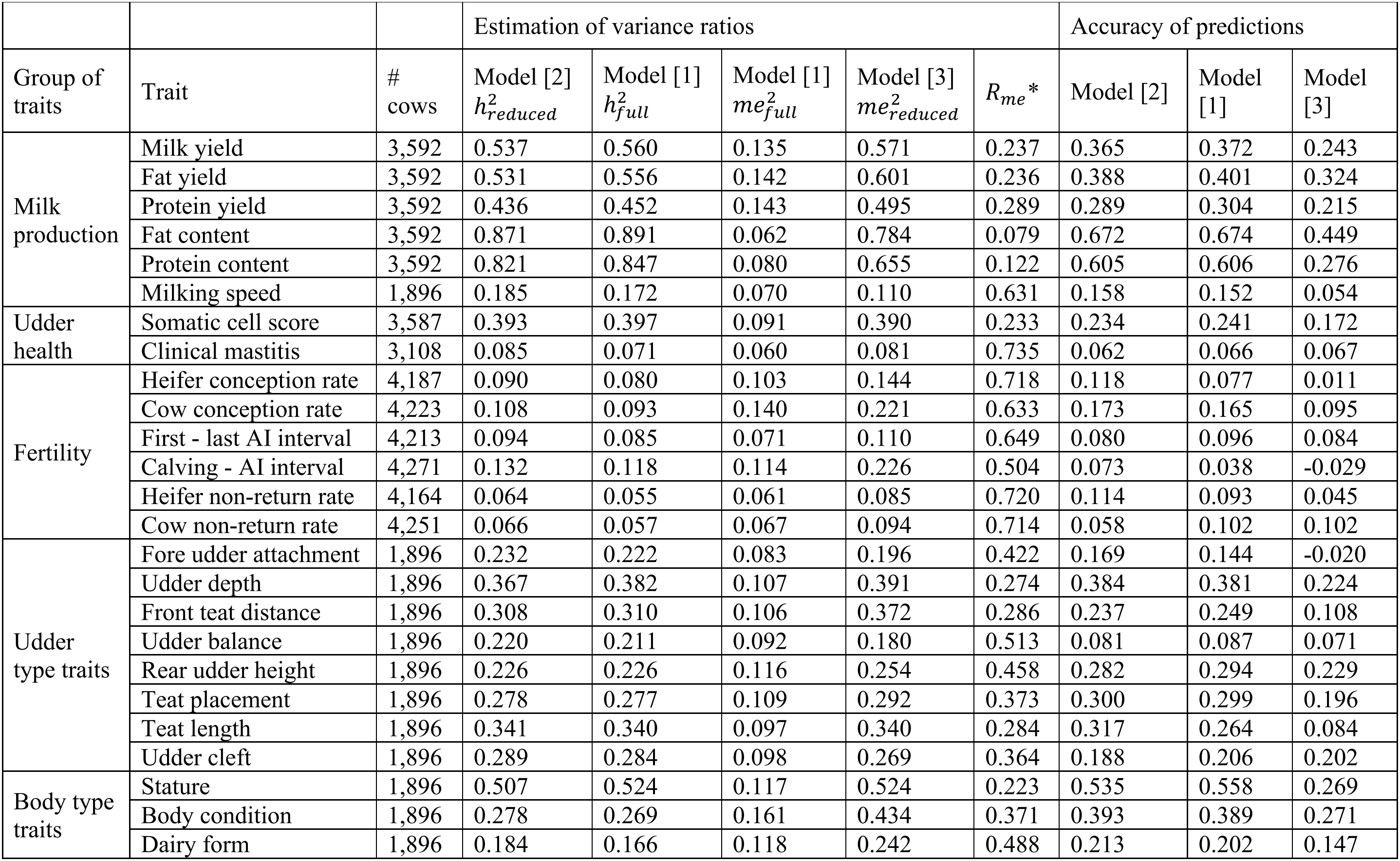
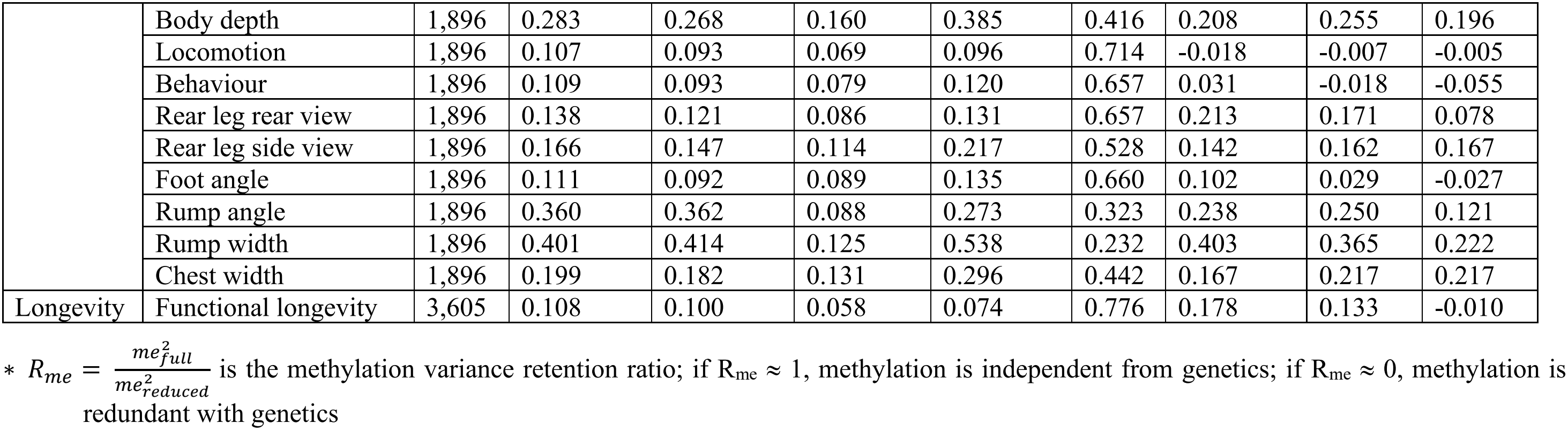
Estimates of genetic and methylation variance component ratios obtained from the full and reduced models for the 33 analyzed traits.

|  |  |  | Estimation of variance ratios |  |  |  |  | Accuracy of predictions |  |  |
| Group of traits | Trait | # cows | Model [2]<br>*h*<sup>2</sup><sub>*reduced*</sub> | Model [1]<br>*h*<sup>2</sup><sub>*full*</sub> | Model [1]<br>*me*<sup>2</sup><sub>*full*</sub> | Model [3]<br>*me*<sup>2</sup><sub>*reduced*</sub> | *R*<sub>*me*</sub>\* | Model [2] | Model [1] | Model [3] |
|---|---|---|---|---|---|---|---|---|---|---|
| Milk production | Milk yield | 3,592 | 0.537 | 0.560 | 0.135 | 0.571 | 0.237 | 0.365 | 0.372 | 0.243 |
|  | Fat yield | 3,592 | 0.531 | 0.556 | 0.142 | 0.601 | 0.236 | 0.388 | 0.401 | 0.324 |
|  | Protein yield | 3,592 | 0.436 | 0.452 | 0.143 | 0.495 | 0.289 | 0.289 | 0.304 | 0.215 |
|  | Fat content | 3,592 | 0.871 | 0.891 | 0.062 | 0.784 | 0.079 | 0.672 | 0.674 | 0.449 |
|  | Protein content | 3,592 | 0.821 | 0.847 | 0.080 | 0.655 | 0.122 | 0.605 | 0.606 | 0.276 |
|  | Milking speed | 1,896 | 0.185 | 0.172 | 0.070 | 0.110 | 0.631 | 0.158 | 0.152 | 0.054 |
| Udder health | Somatic cell score | 3,587 | 0.393 | 0.397 | 0.091 | 0.390 | 0.233 | 0.234 | 0.241 | 0.172 |
|  | Clinical mastitis | 3,108 | 0.085 | 0.071 | 0.060 | 0.081 | 0.735 | 0.062 | 0.066 | 0.067 |
| Fertility | Heifer conception rate | 4,187 | 0.090 | 0.080 | 0.103 | 0.144 | 0.718 | 0.118 | 0.077 | 0.011 |
|  | Cow conception rate | 4,223 | 0.108 | 0.093 | 0.140 | 0.221 | 0.633 | 0.173 | 0.165 | 0.095 |
|  | First - last AI interval | 4,213 | 0.094 | 0.085 | 0.071 | 0.110 | 0.649 | 0.080 | 0.096 | 0.084 |
|  | Calving - AI interval | 4,271 | 0.132 | 0.118 | 0.114 | 0.226 | 0.504 | 0.073 | 0.038 | -0.029 |
|  | Heifer non-return rate | 4,164 | 0.064 | 0.055 | 0.061 | 0.085 | 0.720 | 0.114 | 0.093 | 0.045 |
|  | Cow non-return rate | 4,251 | 0.066 | 0.057 | 0.067 | 0.094 | 0.714 | 0.058 | 0.102 | 0.102 |
| Udder type traits | Fore udder attachment | 1,896 | 0.232 | 0.222 | 0.083 | 0.196 | 0.422 | 0.169 | 0.144 | -0.020 |
|  | Udder depth | 1,896 | 0.367 | 0.382 | 0.107 | 0.391 | 0.274 | 0.384 | 0.381 | 0.224 |
|  | Front teat distance | 1,896 | 0.308 | 0.310 | 0.106 | 0.372 | 0.286 | 0.237 | 0.249 | 0.108 |
|  | Udder balance | 1,896 | 0.220 | 0.211 | 0.092 | 0.180 | 0.513 | 0.081 | 0.087 | 0.071 |
|  | Rear udder height | 1,896 | 0.226 | 0.226 | 0.116 | 0.254 | 0.458 | 0.282 | 0.294 | 0.229 |
|  | Teat placement | 1,896 | 0.278 | 0.277 | 0.109 | 0.292 | 0.373 | 0.300 | 0.299 | 0.196 |
|  | Teat length | 1,896 | 0.341 | 0.340 | 0.097 | 0.340 | 0.284 | 0.317 | 0.264 | 0.084 |
|  | Udder cleft | 1,896 | 0.289 | 0.284 | 0.098 | 0.269 | 0.364 | 0.188 | 0.206 | 0.202 |
| Body type traits | Stature | 1,896 | 0.507 | 0.524 | 0.117 | 0.524 | 0.223 | 0.535 | 0.558 | 0.269 |
|  | Body condition | 1,896 | 0.278 | 0.269 | 0.161 | 0.434 | 0.371 | 0.393 | 0.389 | 0.271 |
|  | Dairy form | 1,896 | 0.184 | 0.166 | 0.118 | 0.242 | 0.488 | 0.213 | 0.202 | 0.147 |
|  | Body depth | 1,896 | 0.283 | 0.268 | 0.160 | 0.385 | 0.416 | 0.208 | 0.255 | 0.196 |
|  | Locomotion | 1,896 | 0.107 | 0.093 | 0.069 | 0.096 | 0.714 | -0.018 | -0.007 | -0.005 |
|  | Behaviour | 1,896 | 0.109 | 0.093 | 0.079 | 0.120 | 0.657 | 0.031 | -0.018 | -0.055 |
|  | Rear leg rear view | 1,896 | 0.138 | 0.121 | 0.086 | 0.131 | 0.657 | 0.213 | 0.171 | 0.078 |
|  | Rear leg side view | 1,896 | 0.166 | 0.147 | 0.114 | 0.217 | 0.528 | 0.142 | 0.162 | 0.167 |
|  | Foot angle | 1,896 | 0.111 | 0.092 | 0.089 | 0.135 | 0.660 | 0.102 | 0.029 | -0.027 |
|  | Rump angle | 1,896 | 0.360 | 0.362 | 0.088 | 0.273 | 0.323 | 0.238 | 0.250 | 0.121 |
|  | Rump width | 1,896 | 0.401 | 0.414 | 0.125 | 0.538 | 0.232 | 0.403 | 0.365 | 0.222 |
|  | Chest width | 1,896 | 0.199 | 0.182 | 0.131 | 0.296 | 0.442 | 0.167 | 0.217 | 0.217 |
| Longevity | Functional longevity | 3,605 | 0.108 | 0.100 | 0.058 | 0.074 | 0.776 | 0.178 | 0.133 | -0.010 |

\* $R_{me} = \frac{me^2_{full}}{me^2_{reduced}}$ is the methylation variance retention ratio; if R<sub>me</sub> ≈ 1, methylation is independent from genetics; if R<sub>me</sub> ≈ 0, methylation is redundant with genetics

All animals were genotyped using the EuroGMD Beadchip. Standard quality-control procedures were applied to genotype data, excluding individuals with a call rate below 95% and SNPs with a call rate below 90%, a minor allele frequency (MAF) lower than 1%, or a Hardy-Weinberg equilibrium test P-value below 10^−4^. After filtering, 54,205 autosomal SNPs remained available for genomic analyses.

### Statistical models

Two complementary Bayesian statistical approaches, both implemented with the BGLR package (Pérez and De Los Campos, 2014) in R (R Core Team 2026), were used to investigate the contribution of genomic and methylation information to phenotypic variation and prediction. First, reproducing kernel Hilbert space (RKHS) models (G. De Los Campos et al. 2009) were used to partition phenotypic variance and evaluate prediction accuracy by modelling genomic and methylation similarity matrices. The RKHS framework allows the incorporation of multiple sources of biological information through kernel matrices describing pairwise similarities among individuals. Here, genomic and methylation similarity matrices were fitted to evaluate the contribution of DNA methylation to phenotypic prediction beyond genomic information alone. Second, a Bayesian variable selection model (BayesC) was fitted directly using the complete SNP and CpG methylation marker matrices, without constructing or using similarity matrices. This approach enabled the identification of individual SNPs and methylation markers (CpGs) contributing most strongly to phenotypic variation.

For all Bayesian analyses, model parameters were estimated by Markov-Chain Monte-Carlo (MCMC) sampling using 100,000 iterations, including a burn-in period of 25,000 iterations and a thinning interval of 5, i.e., 15,000 effective samples.

#### Reproducing kernel Hilbert space (RKHS) models

The RKHS analyses included three models: a full model jointly fitting genomic and methylation similarity matrices [1], a genomic-only model [2], and a methylation-only model [3].

The full model was defined as:

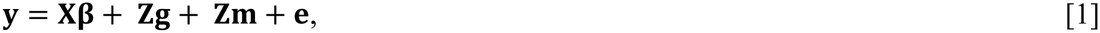

where ***y*** is the vector of YD for the trait under study; **β** is the vector of the fixed effects (overall mean and birth year), associated to the incident matrix **X**;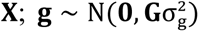 is the vector of random additive genetic effects, , where ***G*** is the genomic relationship matrix constructed from SNP genotypes, according to the second method proposed by VanRaden (VanRaden 2008); 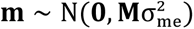 is the vector of random epigenetic effects, where **M** is an epigenetic similarity matrix derived from DNA methylation profiles, constructed in a similar manner as **G**, with each entry corresponding to the pairwise similarities between individuals i and j computed as 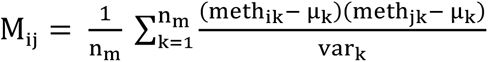, where μ_k_, var_k_, and meth_ik_ denote respectively the mean, variance, and methylation level of individual i at the k-th CpG, and by centring and scaling each molecular marker to a variance of one, **M** ensures that all SNPs and CpG sites contribute equally to the corresponding relationship or similarity matrix; **Z** denotes the corresponding incidence matrix of the phenotypes on both **g** and **m**; and 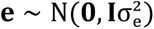 is the vector of residuals.

The reduced models excluded either the epigenetic component of the genetic component, with the elements in these models being the same as those previously defined for the first one:

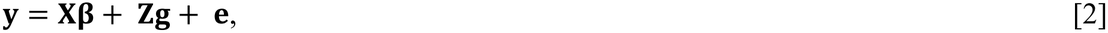

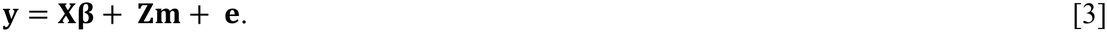

#### Bayes C variable selection model

The BayesC model jointly analysed SNPs and CpGs as two independent sets of predictors. Unlike the RKHS approach, which estimates the overall contribution of each molecular layer through similarity matrices, BayesC performs marker-level variable selection, allowing the identification of genomic and methylation markers with the strongest effects on each trait. Genomic SNPs and CpGs were jointly included in the same model as two independent sets of predictors:

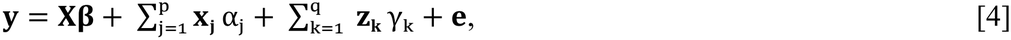

where **y** is the vector of YD for the trait under study; **β** is the vector of fixed effects including year of birth, **X** being the corresponding incidence matrix; **x_j_** and **z_k_** denote respectively the vectors of observed genotypes for SNP j and observed methylation rates of CpG k, , with 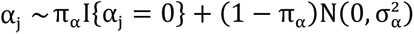 and 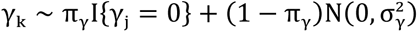 being their corresponding effects, with π_α_ and π_γ_ being the probabilities that these effects were null, and were initialized as 0.99, implying that only a small portion (1%) of markers/CpGs were initially expected to have a measurable effect on the traits;, and 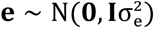 is the vector of random residual.

### Estimation of epigenetic and genetic contributions to phenotypic variance

Heritabilities (h^2^) and the proportion of phenotypic variance that can be attributed to DNA methylation effects (me^2^) were defined using the complete dataset for the full model as:

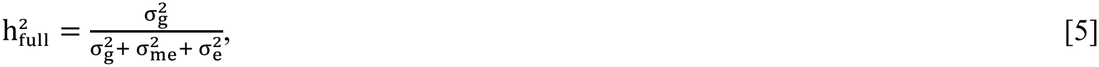

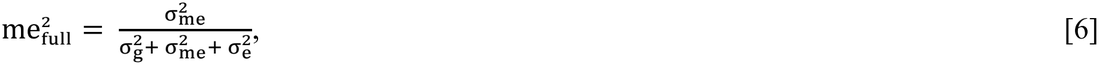

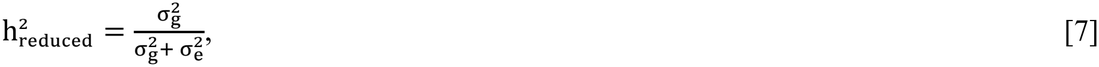

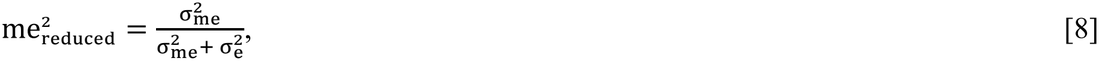

where 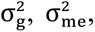 and 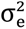 denote respectively the additive genetic, methylation, and residual variances. Finally, 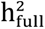 and 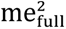were calculated from the obtained estimates of these variance components using the full model [1], and 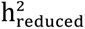 and 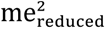 were calculated from the obtained estimated of these variance components using the reduced models [2] and [3] respectively.

Comparisons between variance proportions estimated from the full and reduced models were performed with the objective to assess the extent to which genetic and methylation effects explained common or distinct components of phenotypic variation. To quantify the extent to which epigenetic variance was retained after accounting for genomic relationships, a methylation variance retention ratio was calculated as:

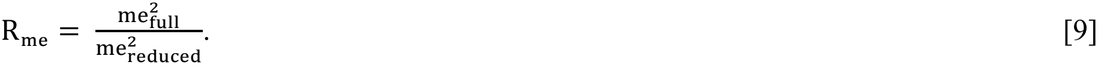

Values of R_me_ close to 0 indicate that methylation information is largely redundant with genomic information, whereas values of R_me_ close to 1 indicate that most methylation information is retained after accounting for genomic relationships.

### Estimation of prediction accuracy in a validation study

For each trait, animals were divided into a training set (approximately 80% of the oldest cows) and a validation set (approximately 20% of the youngest cows), thereby mimicking a forward prediction scenario. To avoid confounding effects due to shared genetic background, cows sharing the same sire were assigned exclusively to either the training or validation set (Suppl. Table 1).

Models [1], [2], and [3] were trained using phenotypic information from the training population, while phenotypes of validation animals were masked during model fitting. Predictions for validation animals were then obtained from each model, corresponding to methylation predictions in Model [3], genomic predictions in Model [2], and combined genomic and methylation predictions in Model [1].

Prediction accuracy was assessed as the Pearson correlation between predicted values and observed phenotypes in the validation population. Given that phenotypes consisted of yield deviations pre-corrected for systematic environmental effects, no additional adjustment was applied. The validation procedure was performed once using a single training–validation partition.

### Identification of the most informative SNPs and CpG sites

The BayesC model [4] was used to estimate posterior inclusion probabilities (PIP) for all SNPs and CpG sites. The PIP corresponds to the proportion of MCMC iterations in which a marker is included in the model with a non-zero effect, and therefore reflects the strength of evidence supporting its association with the trait. SNPs and CpG sites were ranked according to their PIP values, and those with the highest PIP were considered the most informative for the trait under study.

## Results

### Proportion of genetic and methylation contributions to phenotypic variance

A total of 35 economically important traits related to milk production, fertility, udder health, type traits, and longevity were analyzed. Depending on the trait, between 1,896 and 4,271 cows were available for analysis (Table 1).

Yield deviation (YD) heritability estimates obtained with the genomic-only model [2] ranged from 6.4% to 87.1%. These estimates refer to YD, which includes repeated records for some traits, and should therefore be interpreted in light of the repeated measurements, which may contribute to the high heritability values. When DNA methylation was included in the full model [1], heritability estimates ranged from 5.5% to 89.1%. Overall, the inclusion of DNA methylation resulted in only limited changes in heritability estimates, indicating that the genomic component remained largely stable after accounting for methylation information.

When genomic and DNA methylation effects were jointly fitted (Model [1]), the methylation component accounted for an average of 10.1% of the total phenotypic variance. Its contribution varied across trait categories, ranging from 6.2% to 14.3% for milk production traits, 6.1% to 14.0% for fertility traits, 6.0% to 9.1% for udder health traits, 6.9% to 13.1% for type traits, and 5.8% for functional longevity (Table 1).

### Overlap between genomic and methylation information

To further characterize the information captured by the methylation profiles, a methylation-only model [3] was also fitted. In this model, substantially larger methylation variance ratios were obtained, reaching 49.5% to 78.4% for milk production traits, 12.0% to 53.8% for type traits, 8.5% to 22.6% for fertility traits, 8.1% to 39.0% for udder health traits, and 7.4% for functional longevity. These results suggest that the methylation profiles generated by the EpiChip capture not only epigenetic variation but also a substantial proportion of genetically determined variation. Consequently, jointly fitting genomic and methylation similarity matrices reduced the variance attributed to the methylation component, indicating that part of the information captured by the EpiChip overlaps with genomic information.

The complementarity between genomic and methylation information was quantified using the ratio *R_me_*, where values close to 0 indicate that methylation information is largely redundant with genomic information, whereas values close to 1 indicate greater independence between the two sources of information. Values ranged from 0.079 to 0.776 across traits, demonstrating that the degree of overlap between genomic and methylation information was highly trait-dependent. The lowest values were observed for milk composition traits (0.079 and 0.122 for fat and protein contents, respectively), indicating that the methylation profiles were almost entirely redundant with genomic information for these traits. In contrast, the highest values (greater than 0.700) were obtained for fertility traits - including heifer conception rate, heifer non-return rate, and cow non-return rate, functional longevity, and clinical mastitis (Table 1). These results suggest that methylation profiles provide substantially more information complementary to genomic variation for functional traits than for milk production traits.

### Gain in prediction accuracy when adding an epigenetic component

Using the genomic-only model [2], phenotypic prediction accuracy ranged from -0.02 to 0.67 depending on the trait (Table 1). Incorporating methylation information in the full model [1] improved prediction accuracy for 19 of the 35 traits analyzed, including the five milk production traits (+0.1 to +1.6 percentage points), two fertility traits (+1.6 to +4.5 points), the two udder health traits (+0.4 to +0.7 points), and ten type traits (+0.6 to +5.0 points). The largest improvements were observed for chest width (+5.0 points), body depth (+4.6 points), and cow non-return rate (+4.5 points), one of the least heritable traits included in this study. Conversely, prediction accuracy decreased for the remaining 16 traits. Across all 35 traits, the average change in prediction accuracy was −0.39 percentage points, indicating that the addition of methylation information did not improve overall predictive performance, despite the gains observed for several individual traits.

To determine whether the improvements resulted from changes in genomic predictions or from the additional methylation component, genomic predictions obtained from the full model [1] were compared with those from the genomic-only model [2]. Across all traits, prediction accuracies based on the genomic component alone were almost identical between the two models, indicating that the improvement in prediction accuracy was mostly attributable to the additional methylation information rather than to changes in the estimation of genomic effects.

When the methylation-only model [3] was considered, prediction accuracies were generally lower than those obtained with the genomic-only model [2]. Only six traits showed comparable accuracies with the methylation-only model, namely clinical mastitis, cow non-return rate, udder cleft, locomotion, rear leg side view, and chest width. These results confirm that methylation profiles cannot replace genomic information for phenotype prediction but can provide complementary information when jointly modelled with genomic data.

### Most informative SNPs and CpGs

The BayesC analyses revealed substantial differences among traits in both the number of informative SNPs and CpGs identified. At the posterior inclusion probability (PIP) threshold of 0.10, the number of selected CpGs ranged from zero marker for 12 traits to 54 for milk fat content, whereas the number of selected SNPs ranged from zero for locomotion functional longevity to 723 for milk protein content (Table 2). Functional longevity was unique among all traits in exhibiting more informative CpGs than SNPs (34 vs 6 markers). In contrast, all other traits were characterized by substantially larger numbers of informative SNPs than CpGs. The distribution of the number of traits associated with each marker was similar between CpGs and SNPs (Figure 2).

**Figure 2.**
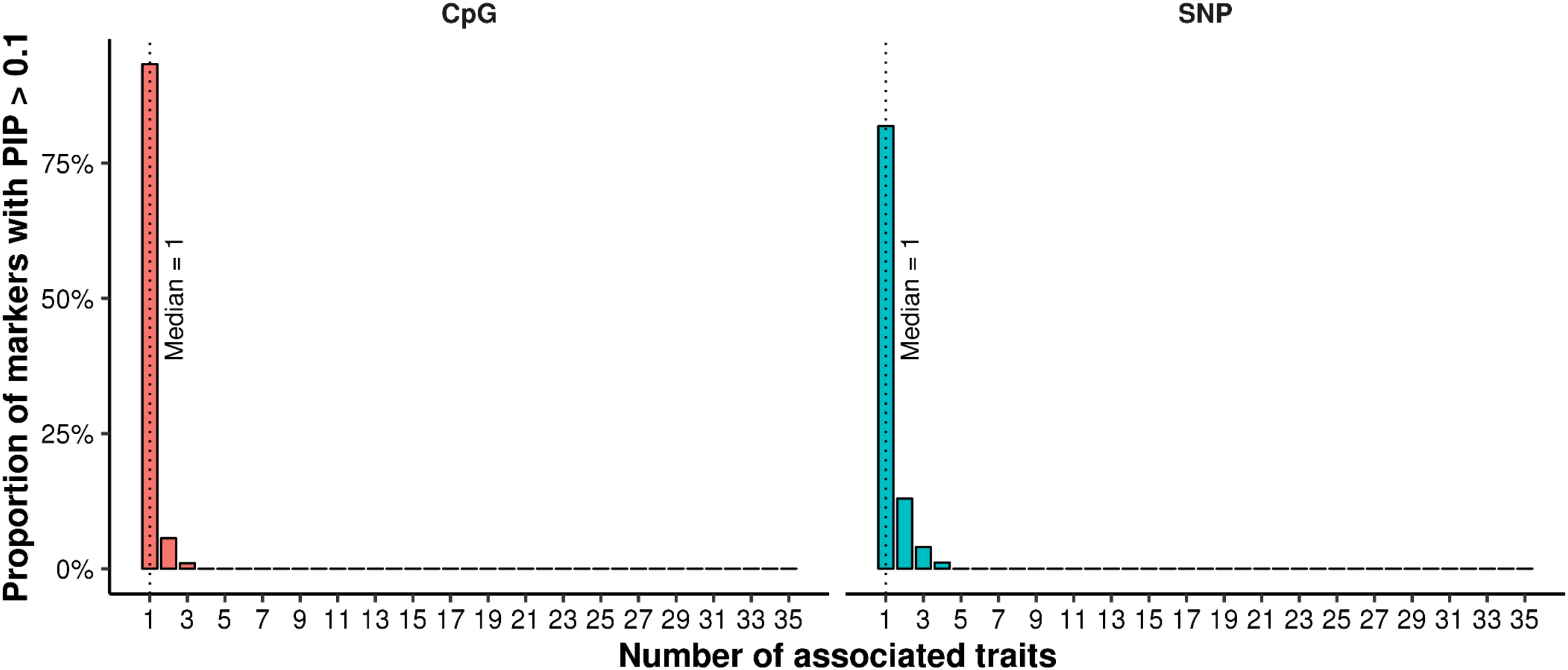
Distribution of the number of associated traits per SNP and CpG marker

**Table 2.**
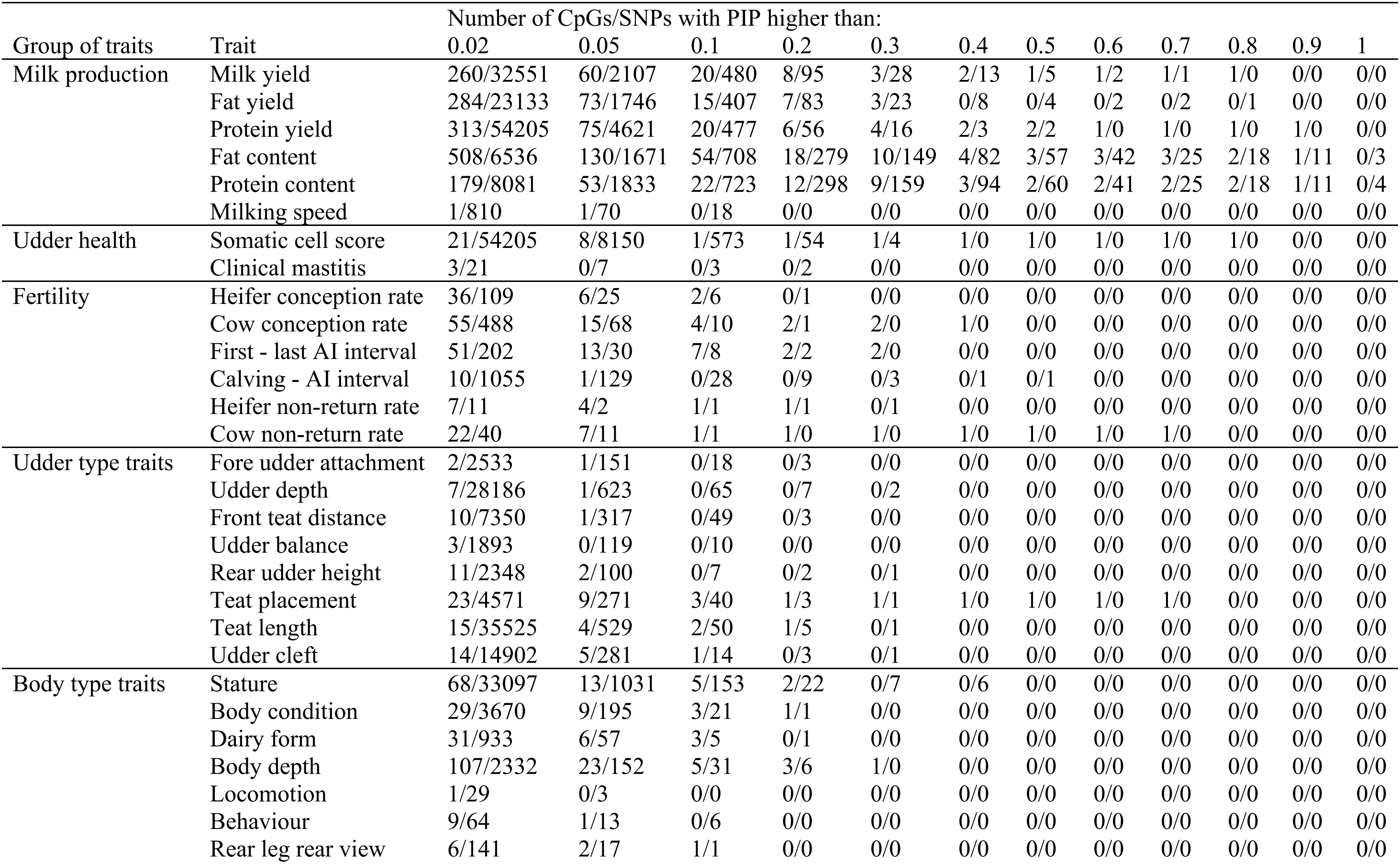
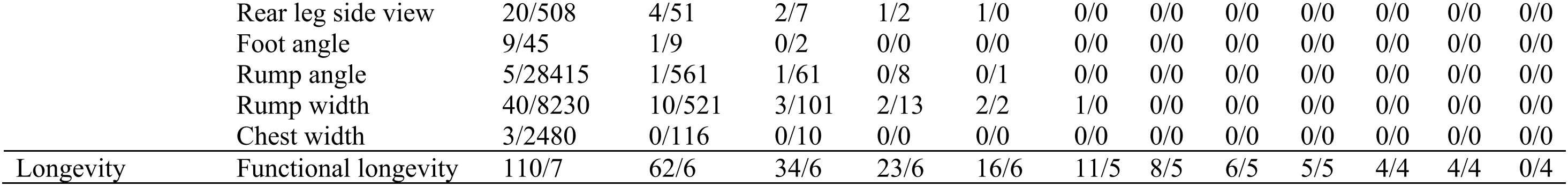
Cumulative distributions of CpGs and SNPs depending on the posterior inclusion probability (PIP)

The marked differences observed among traits prompted us to investigate whether the number of informative CpGs was related to the additional information provided by DNA methylation beyond genomic relationships. The number of CpGs with PIP > 0.10 was compared with both the methylation variance retention ratio (Rme) and the additional proportion of phenotypic variance explained by including DNA methylation in the prediction model (Figure 3). Traits showing the largest increase in explained variance generally combined intermediate to high Rme values with relatively large numbers of informative CpGs. This pattern was particularly evident for several fertility traits, which exhibited high Rme values (0.5–0.8), substantial increases in explained variance, and tens to hundreds of informative CpGs. In contrast, milk composition traits (fat and protein contents), despite harbouring the largest numbers of informative CpGs, displayed very low Rme values together with only limited additional variance explained. Functional longevity showed a different pattern: despite exhibiting a relatively high Rme value and being the only trait with more informative CpGs than SNPs, the inclusion of DNA methylation did not increase the proportion of phenotypic variance explained. Overall, these results show that the number of informative CpGs alone does not predict the additional contribution of DNA methylation, which also depends on the degree of complementarity between methylation and genomic information.

**Figure 3.**
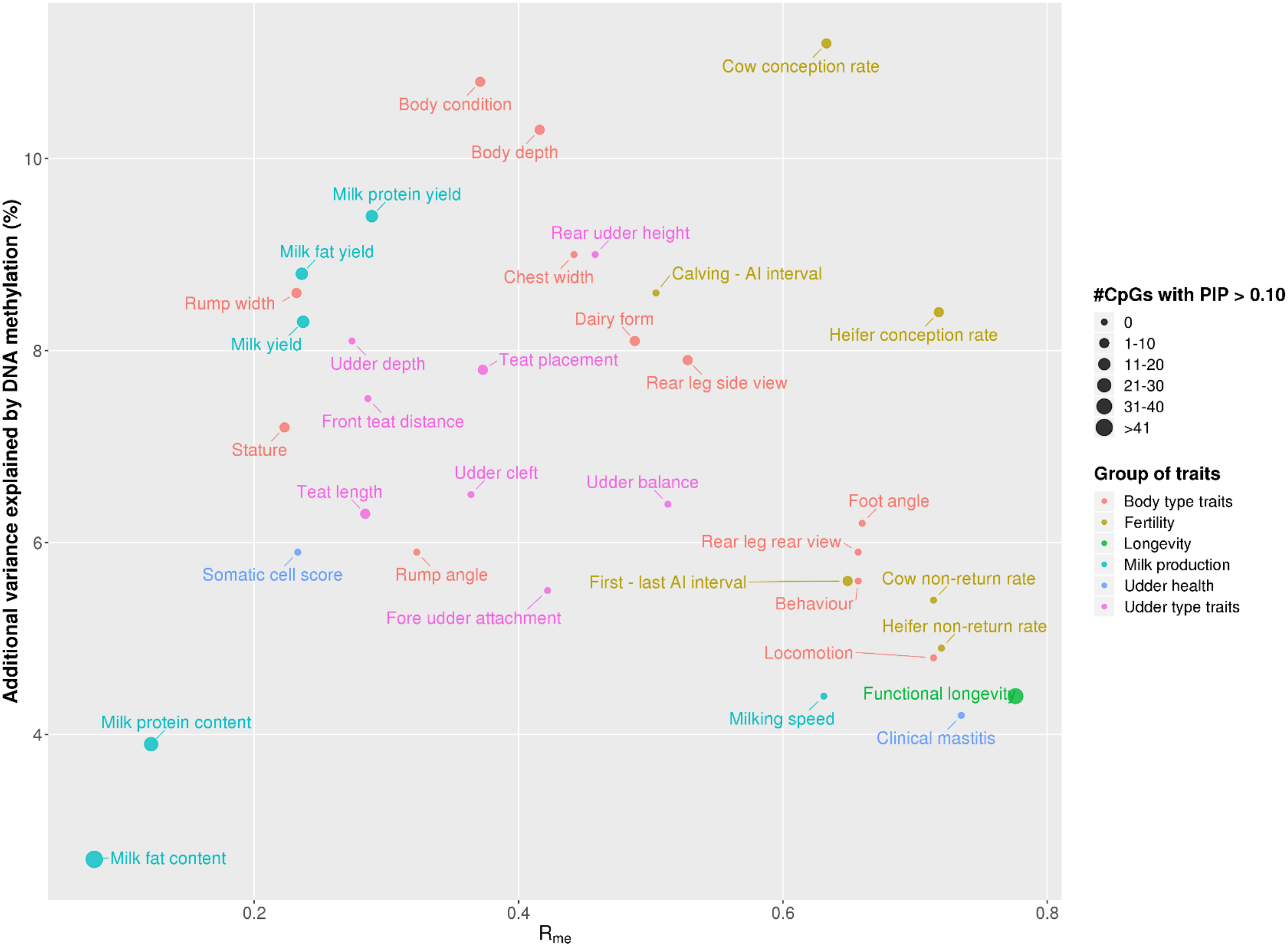
Relationship between the methylation variance retention ratio (R_me), the additional proportion of variance explained by DNA methylation, and the number of informative CpGs across traits.

The comparison of 1-Mb genomic windows containing at least one marker associated with a trait (PIP ≥ 0.02) revealed an overlap between genetic and epigenetic signals (Figure 4). A total of 1,510 genomic windows contained at least one associated SNP, whereas 171 windows contained at least one associated CpG. Among these, 125 windows were common to both marker types. Thus, almost ¾ of the genomic windows harbouring associated CpGs also contained at least one associated SNP.

**Figure 4.**
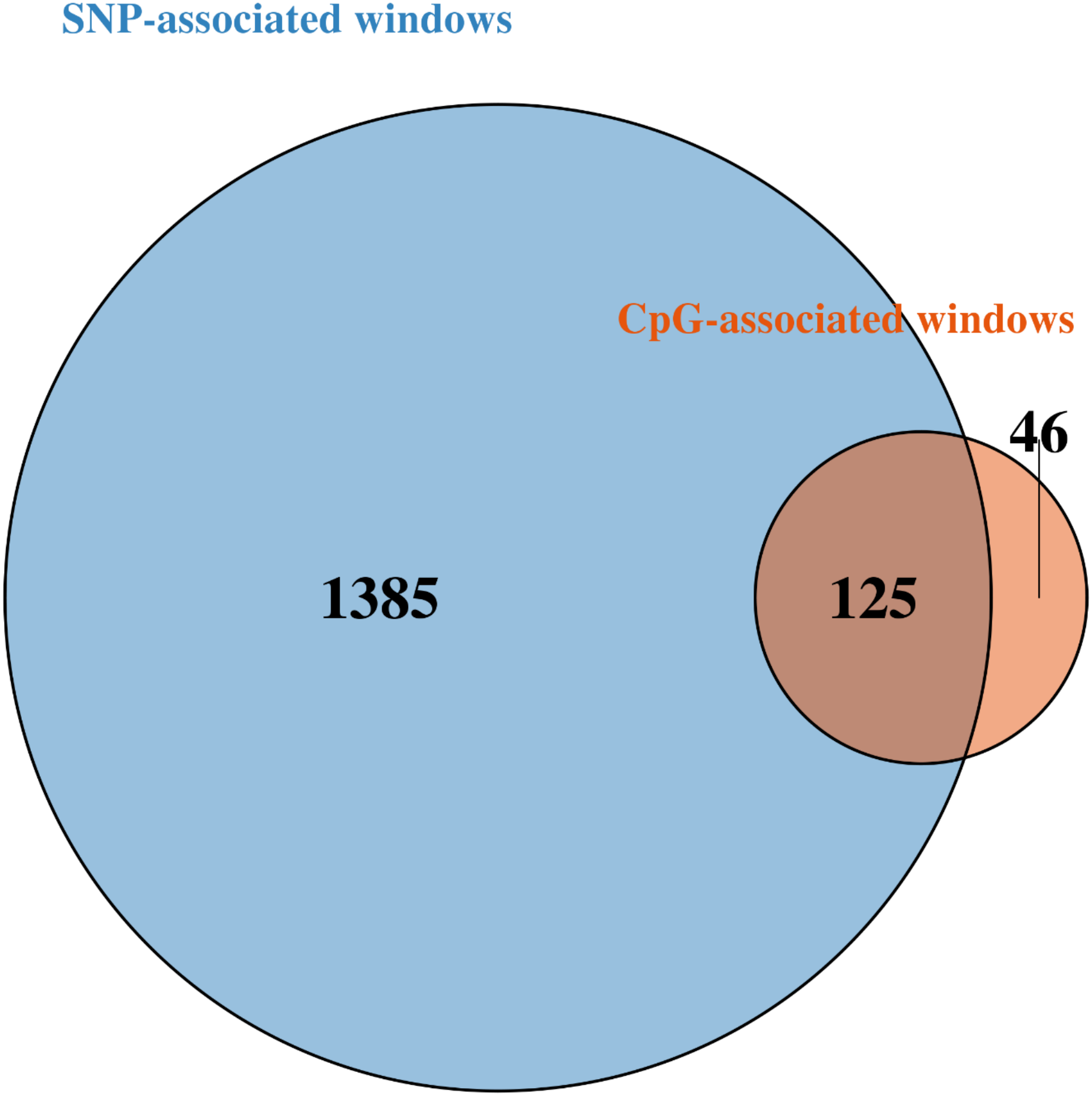
Overlap of 1-Mb genomic windows containing trait-associated SNPs and CpGs

Shared windows were distributed across almost all autosomes and involved mainly milk production traits and functional longevity (Figure 5). Several regions displayed particularly strong overlap, combining multiple associated SNPs and CpGs with associations involving several traits (Suppl. Table 2). For instance, the regions on chromosome 18 (62-63 Mb), 10 (101-102 Mb), 16 (80-81 Mb), 14 (13-14 Mb), and 23 (50-51 Mb) contained 7 to 25 SNPs and 10 to 12 CpGs associated with different traits. Although most shared regions involved milk-related traits, several overlaps were observed between production or conformation traits and functional traits, including functional longevity, fertility and udder health. These shared genomic windows highlight regions where genetic and epigenetic signals converge and may contribute to the genetic architecture of complex traits.

**Figure 5.**
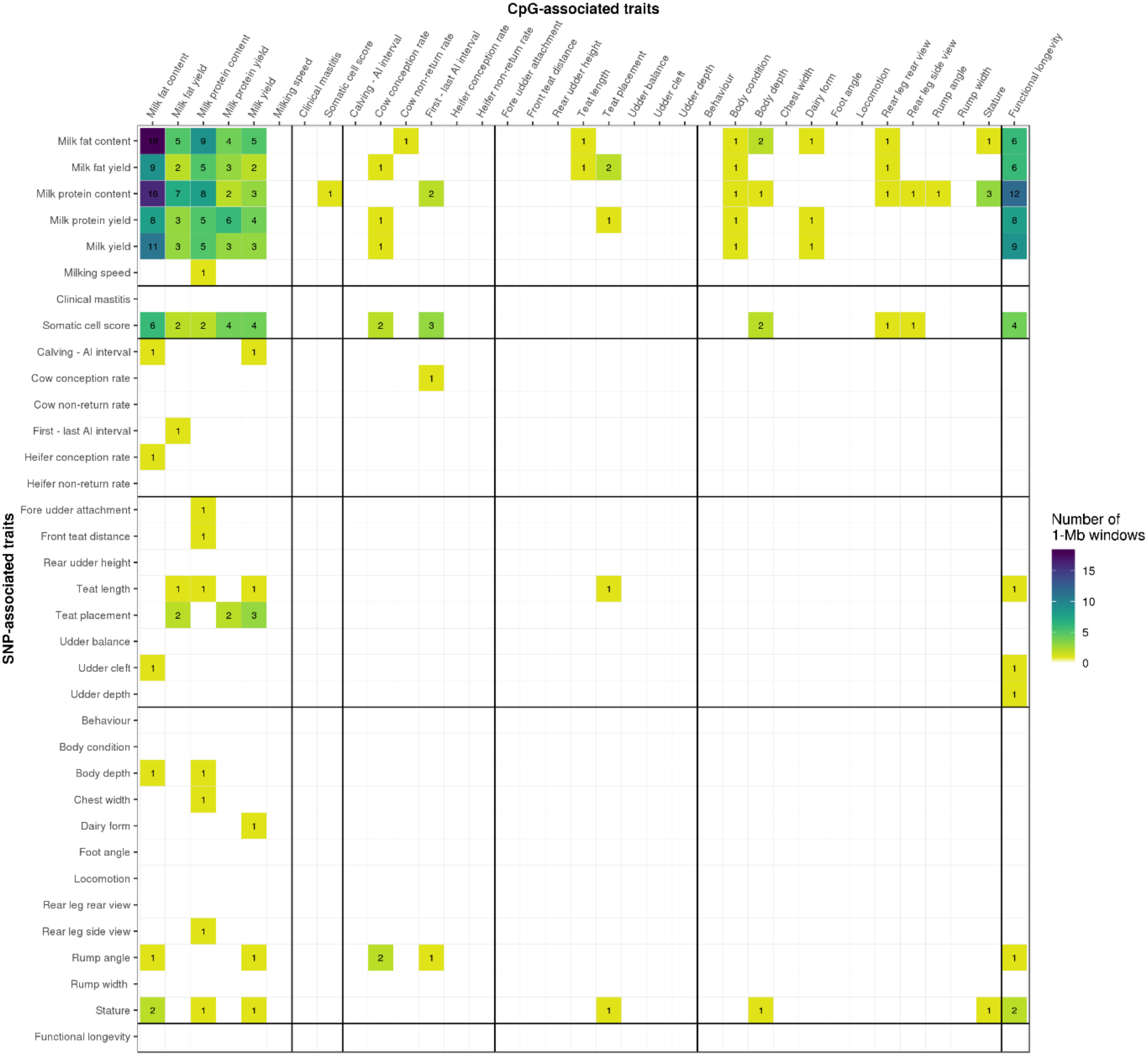
Shared 1-Mb genomic windows between SNP- and CpG-associated regions across traits

Increasing the PIP threshold rapidly reduced the number of retained markers for both molecular datasets, indicating that only a limited subset of SNPs and CpGs showed strong support for non-zero effects. When considering only CpGs and SNPs with a PIP ≥ 0.80, 11 CpG-trait combinations involving 10 distinct CpGs and 41 SNP-trait combinations involving 39 distinct SNPs remained. The CpGs were located in different genomic regions and were associated with milk yield and composition on chromosomes 10, 12, 15, 24, and 25, and with functional longevity on chromosomes 1, 3, 4, and 26. Most SNPs were associated with milk composition, with 35 SNPs distributed on chromosomes 3, 4, 5, 7, 10, 11, 14, 15, 16, 19, 20, 21, 23, and 29. The remaining four SNPs, located on chromosomes 5, 15, and 18, were associated with functional longevity. The CpGs and SNPs with the highest PIPs were located in different genomic regions, suggesting that the most contributing markers may capture complementary sources of information about the traits studied.

## Discussion

This study investigated the contribution of blood DNA methylation to the genetic architecture and prediction of complex traits in Holstein cows. By jointly modelling genomic and methylation similarity matrices across 35 traits, we quantified the proportion of phenotypic variance associated with methylation profiles and assessed the extent to which this information overlapped with or complemented genomic information. We further identified individual SNPs and CpGs contributing most strongly to trait variation. Finally, we considered the implications of these findings for the potential use of DNA methylation as a complementary source of information in genomic selection.

### Blood DNA methylation captures a measurable component of phenotypic variation

In this study, DNA methylation was associated with a measurable proportion of phenotypic variance across the traits studied. In the full model, which jointly accounted for genomic and methylation information, the methylation component accounted for 10.1% of phenotypic variance on average, with estimates ranging from 5.8% to 16.1% across traits.

Despite these differences in the contribution of methylation, estimates of genomic heritability were only modestly affected by including the methylation component in the model. This indicates that the methylation-associated variance captured by the joint model did not simply replace the variance attributed to genomic relationships. The methylation variance component should therefore not be interpreted as an epigenetic heritability or as the proportion of phenotypic variance causally attributable to DNA methylation. Rather, it represents the proportion of variance associated with differences in methylation profiles, as captured by the methylation similarity matrix.

The contribution of DNA methylation to phenotypic variation has been investigated using quantitative genetic and variance-components approaches, but remains relatively poorly characterized empirically, particularly in livestock species. Almeida et al. (Almeida et al. 2018) used a variance-component approach in which methylation-based covariance matrices were fitted alongside a genetic relationship matrix to quantify the contribution of DNA methylation profiles. In their analysis, methylation patterns around the *TMEM5* gene accounted for nearly 4% of the phenotypic variance in HDL concentration. More recently, substantially larger methylation-associated variance components, ranging from approximately 24% to 80%, have been reported across human traits (Trejo Banos et al. 2020; Hillary et al. 2022), and a contribution of 65% was estimated for plant height in Arabidopsis (Hu et al. 2015). However, these estimates are not directly comparable with those obtained in the present study, as they were derived from different species, traits and modelling strategies, and did not necessarily account jointly for genomic and methylation similarity. In particular, Browne et al. (Browne et al. 2021) showed that the proportion of phenotypic variance associated with DNA methylation can decrease when genomic variation is accounted for. Our results are consistent with this observation and further show that, when genomic and methylation information are jointly modelled, the magnitude of the methylation-associated component varies substantially among complex traits.

### Genomic and methylation information provide trait-dependent complementary information

The comparison of genomic and methylation-based models further showed that the contribution of DNA methylation cannot be interpreted independently of the genomic information captured by SNP genotypes. Consistently with the findings of Browne et al. (Browne et al. 2021), when methylation profiles were fitted alone, the proportion of phenotypic variance associated with methylation was substantially higher than in the joint model for most traits. This reduction after accounting for genomic relationships indicates that a considerable fraction of the information captured by the methylation profiles is shared with genomic information. Such overlap is consistent with the existence of genetically influenced variation in DNA methylation. In cattle, recent genome-wide meQTL studies have demonstrated widespread genetic regulation of DNA methylation, both in bull sperm (Fouéré et al. 2025) and in blood in the same cohort analyzed in the present study (Fouéré et al. 2026), with a predominance of local genetic effects. Similar patterns have been extensively reported in human blood, where a substantial proportion of CpGs are influenced by nearby genetic variants (Gaunt et al., 2016; Villicaña et al., 2023). Beyond genetic effects, DNA methylation is also influenced by physiological and environmental factors. Blood cell composition and age substantially affect bovine DNA methylation (Ribeiro et al. 2022; Powell et al. 2023), while associations with nutritional and environmental factors have also been reported (Del Corvo et al. 2021; Amorín et al. 2023; Boucher et al. 2026). Although some of these sources of variations were accounted for in the present study, residual physiological and environmental effects may remain.

Importantly, the extent of this overlap varied considerably among traits. The low complementarity observed for milk composition traits, particularly fat and protein content, suggests that the methylation profiles provide little information beyond that already captured by genomic relationships for these traits. In contrast, milk yields, and some fertility and type traits showed substantially higher complementarity, indicating that methylation profiles may capture biological variation that is less well represented by the genomic information available in this study. This difference between trait categories is particularly interesting because fertility traits are generally characterized by lower heritability than milk composition traits and are strongly influenced by environmental and management factors (Montaldo et al. 2010; Berry et al. 2014). DNA methylation measured in blood may therefore reflect, at least partly, physiological states or biological processes that are not fully captured by genotype. Recent evidence in dairy cattle showing differential blood-cell methylation between fertile and subfertile cows provides support for this hypothesis (Bouzeraa et al. 2026).

The prediction results provide further support for this interpretation. The addition of methylation information improved prediction accuracy for 19 of the 35 traits, while genomic predictions obtained from the full and genomic-only models remained almost unchanged. Thus, the gain in prediction accuracy was not accompanied by a substantial change in the genomic predictions, supporting the interpretation that the additional predictive ability arose from information contributed by the methylation component. The largest improvements were observed for several type traits and for cow non-return rate, one of the less heritable traits considered. Lowly heritable traits are generally more challenging to predict from genomic information alone (Guarini et al. 2018), and previous work in dairy cattle has shown that incorporating complementary physiological information can improve the prediction of fertility-related traits (e.g., milk progesterone profiles; (Tenghe et al. 2018)). This suggests that methylation profiles may be particularly informative when a substantial fraction of phenotypic variation is not efficiently captured by genomic relationships alone, i.e., when heritability is low. Nevertheless, the magnitude of the improvement was generally modest, indicating that, in the context of this study, DNA methylation should be considered as a complementary source of information rather than as a replacement for genomic prediction (G. E. Liu 2026).

The relationship between the number of informative CpGs and the additional information provided by methylation also emphasizes that marker number alone is insufficient to characterize the relevance of the methylation component. Milk fat and protein contents, for example, displayed among the largest numbers of associated CpGs but very low complementarity and only limited gains in explained variance. Conversely, several fertility traits combined fewer informative CpGs with high complementarity and larger improvements in prediction. This indicates that the biological or statistical relevance of methylation signals depends not only on the number of associated sites but also on the extent to which these sites capture information that is not already represented by genomic variation. Functional longevity provides an additional illustration of this point, as it was characterized by a relatively high complementarity and more informative CpGs than SNPs, yet the inclusion of methylation did not improve the proportion of variance explained. This discrepancy suggests that association with a trait and predictive contribution beyond genomic information are distinct properties.

### Shared genomic regions and previously reported QTL

The genomic distribution of associated markers revealed a substantial spatial convergence between genetic and methylation signals. Almost all the 1-Mb windows containing associated CpGs also contained at least one associated SNP, indicating that methylation associations were always located in genomic regions also implicated by genetic variation. Importantly, several of these shared regions correspond to genomic intervals previously associated with the same or related traits in cattle, providing additional support for their potential biological relevance.

One of the region including the highest number of CpGs with a PIP higher than 0.10 is between 62 and 63 Mb on chromosome 18.

The strongest example was observed on BTA14 at 0–1 Mb, where multiple SNPs and CpGs were associated with milk production traits and somatic cell score. This region lies within a well-established QTL-rich region of the bovine genome. Previous QTL mapping studies have identified numerous QTL for milk yield, fat and protein production and composition in the proximal region of BTA14, with a particularly high concentration of QTL within the first few megabases. The well-established *DGAT1* locus, located in this region, is a major determinant of milk fat and protein composition in dairy cattle (Grisart et al. 2002; Winter et al. 2002). The convergence of multiple genetic and methylation associations observed here therefore occurs in a genomic region with strong and well-established relevance for dairy production.

Other shared regions also overlapped previously reported QTL. The BTA19 region at 50–51 Mb, which contained SNPs and CpGs associated with several milk production traits and rear leg rear view is located in a genomic region previously associated with milk fat and fatty acid traits (Bouwman et al. 2014; Tribout et al. 2020; Sanchez et al. 2019), supporting its relevance for lipid-related variation in dairy cattle. Similarly, the BTA15 region at 28–29 Mb, containing genetic and methylation associations with several milk production traits, falls within a previously reported QTL region associated with milk fat yield and fatty acid composition (Bouwman et al. 2011) as well as milk protein composition (Schopen et al. 2011; Tribout et al. 2020).

Interestingly, the BTA17 region at 51–52 Mb, which contained SNP associations with calving interval and milk traits together with a CpG associated with milk traits, is located close to a locus recently associated with spontaneous abortion in primiparous Holstein cows. Suarez et al. (Suarez et al. 2025) identified a locus at approximately 51 Mb on BTA17, with *NCOR2* proposed as a positional candidate gene. Notably, the CpG associated with milk yield in the present study is located at 51,188,085 bp, within the upstream region of *NCOR2* and co-localized with an enhancer (Kern et al. 2021). More broadly, genomic regions jointly supported by genetic and methylation associations may provide candidate regions for investigating the biological mechanisms underlying the antagonistic relationship between milk production and fertility in dairy cattle (Strucken et al. 2012; Berry et al. 2016).

Taken together, the overlap with previously reported QTL indicates that the shared genomic windows identified through SNP and CpG associations are enriched for regions previously associated with economically important traits. Some of these regions, particularly those combining signals across production and fertility traits, may therefore represent promising candidates for investigating shared biological mechanisms underlying multiple traits. However, the presence of SNP and CpG associations within the same 1-Mb window does not establish that they correspond to the same causal signal. The relatively broad genomic resolution used here, together with linkage disequilibrium and the presence of multiple QTL within some regions, prevents direct inference about the relationship between individual SNPs, CpGs and causal variants. Nevertheless, integrating methylation associations with genetic signals and previously reported QTL provides a useful strategy for prioritizing genomic regions for functional investigation (Fang et al. 2019).

### Most informative CpGs largely map outside previously reported QTL regions

In contrast, most of the CpGs with the highest posterior inclusion probabilities (PIP ≥ 0.8) were not located in genomic regions reported as QTL in large-scale GWAS, including studies involving approximately 300,000 Holstein cows (Jiang et al. 2019) and 50,000 Holstein bulls (J. Wang et al. 2025). Of the 10 most informative CpGs identified in our study, only two were located in QTL regions reported by Wang et al. (J. Wang et al. 2025): one on chromosome 14, associated with milk protein content, and one on chromosome 25, associated with the total merit index. In our study, the CpGs located in these regions were associated with functional longevity and milk fat content, respectively, and were located within *GRHL2* and *EPO*. For the eight remaining CpGs, located on chromosomes 1 (*ENSBTAG00000052342*), 10 (*KLHL33*), 12 (*ARL11*), 15 (intergenic region), 17 (*PRR14L*), 19 (*SOCS3*), 24 (downstream of *IMPACT*), and 26 (near *PAOX*), no QTL were reported in the vicinity in either study. These findings suggest that methylation-based analyses may highlight candidate genomic regions that are not captured by conventional GWAS, although differences in the traits, populations and statistical approaches considered should also be taken into account.

Two of these CpGs overlapped with ATAC-seq peaks in the bovine regulatory element catalogue developed by Yuan et al. (Yuan et al. 2023). The CpG located within *KLHL33*, associated with milk protein content, overlapped a ubiquitous peak, indicating that the region is accessible across a broad range of tissues. The CpG located within *PRR14L*, associated with functional longevity, overlapped an ATAC-seq peak assigned to the central nervous system. These overlaps provide independent evidence that the two loci lie within regions of open chromatin and support their prioritization for further investigation. However, chromatin accessibility alone does not demonstrate that methylation at these sites affects gene expression or contributes directly to the associated traits.

Among the other candidate CpGs, the site located within *SOCS3* and associated with somatic cell count is of particular interest. SOCS3 acts as a negative regulator of cytokine signalling, including the JAK–STAT pathway, and plays an important role in the regulation of inflammation and immune responses (White et Nicola 2013; Carow et Rottenberg 2014). This provides a plausible biological context for the association with somatic cell count, although a direct relationship with mammary inflammation remains to be demonstrated. The CpG located within *GRHL2* and associated with functional longevity may also be of interest, as *GRHL2* encodes a transcription factor involved in epithelial differentiation and cell-junction regulation (Werth et al. 2010). However, the link between these functions and functional longevity remains speculative. The other candidate loci, including *PAOX* and *IMPACT*, may also merit further investigation, but their functional implications for the associated traits are currently unclear. Overall, these candidate loci provide hypotheses for future functional studies rather than evidence of causal mechanisms, particularly because DNA methylation was measured in blood and the annotated gene is not necessarily the direct target of the CpG.

### Implications for genomic selection

The results of this study also raise the question of whether DNA methylation profiles could contribute to genomic selection by providing information beyond that captured by SNP-based genomic relationships. The improvement in prediction accuracy observed for 19 of the 35 traits indicates that methylation profiles can provide additional predictive information for a subset of economically important traits. However, the generally modest gains suggest that methylation should be considered as a complementary rather than an alternative source of information to genomic markers. This is consistent with previous proposals that epigenetic information could complement genomic prediction, particularly for complex traits influenced by biological and environmental factors (Chavatte-Palmer et al. 2018).

An important distinction is that predicting phenotypic performance does not necessarily improve the prediction of transmissible genetic merit. In the present study, methylation improved the prediction of yield deviations, but these results do not establish that it would improve the prediction of breeding values. DNA methylation profiles can reflect genetic background, as well as physiological state and environmental exposure, and their stability and heritability may vary substantially across genomic regions and tissues. In the same Holstein cohort and using the same EpiChip platform, Fouéré et al. (Fouéré et al. 2026) estimated an average heritability of 24.6% across CpG sites, indicating that blood methylation levels have a substantial genetic component. However, methylation patterns are also influenced by age, as shown in other bovine populations (Ribeiro et al. 2022). Before methylation profiles can be incorporated into routine genetic evaluations, it will therefore be necessary to identify signals that are sufficiently stable and heritable to provide information relevant information across generations.

Methylation information could be particularly relevant for traits that are difficult or expensive to measure early in life, such as fertility, health and longevity. Cross-tissue concordant regions of systemic interindividual variation (CoRSIVs) may represent promising candidates because they show stable inter-individual methylation differences across tissues and are influenced by both genetic and environmental factors (Chang et al. 2024). Such regions could potentially provide more stable epigenetic biomarkers than individual tissue-specific CpGs. However, whether their methylation levels are sufficiently variable across individuals and stable across age, environment and generations to contribute to genetic evaluation remains to be established. Further studies will therefore be required to determine whether CoRSIVs or other stable methylation features are associated with breeding values, whether their predictive value is maintained across populations and generations, and whether their measurement early in life can improve the accuracy of selection for difficult-to-measure traits.

The practical implementation of methylation-based prediction will also depend on the robustness of the predictive gains and the cost and logistics of epigenotyping, including sample collection, laboratory processing, data storage and integration into genetic evaluation pipelines. One possible approach would be to develop a combined SNP–CpG array to obtain genomic and methylation information from the same sample. However, this would present technical challenges because methylation profiling generally relies on bisulfite conversion, which converts unmethylated cytosines into uracils and subsequently thymine. This alters the DNA sequence used for genotyping and can interfere with the direct interrogation of SNPs involving cytosine bases, requiring specific assay designs or complementary genotyping strategies.

Finally, because methylation profiles can reflect environmental and physiological exposure as well as genetic background, they may provide information on environmental variation that is not captured by conventional genomic markers. Such information could help characterize herd or management effects or help identify and model genotype-by-environment interactions (G×E). This application would require determining which methylation signals reliably capture relevant environmental variation while remaining sufficiently robust across individuals, tissues and sampling conditions.

## Conclusions

Overall, this study shows that blood DNA methylation captures additional predictive information for a broad range of economically important traits in dairy cattle. Methylation improved prediction accuracy for 19 of the 35 traits studied, with the largest gains observed for several fertility and type traits. Although some methylation information overlapped with genomic variation, the extent of complementarity was highly trait-dependent and was not simply related to the number of informative CpGs. The identification of genomic regions supported by both SNP- and CpG-based analyses, including regions previously implicated in production and fertility, further illustrates the potential of integrating genetic and epigenetic information to investigate the biological architecture of complex traits. From a breeding perspective, these findings support considering DNA methylation as a complementary source of predictive information rather than a replacement for genomic data. Further studies are needed to determine whether stable and heritable methylation features can improve the prediction of breeding values and ultimately contribute to genomic selection.

## Declarations

## Acknowledgements

We acknowledge the breeding companies that provided biological samples and access to cows’ genotypes. We thank G. Potier, L. Le Berre, H. Jammes, C. Richard and V. Gélin for blood collection, and F. Ali, A. Asset, A. Bonnet, A. Chaulot-Talmon, M. C. Deloche and A. Raja Ravi Shankar for their support with preparing and handling the samples used in this study.

## Author contributions

MPS, MB, SF, HK, and DB conceived and designed the study. MPS, FB, CF, BCDC, and DB developed the methodological framework. FB and MPS performed the statistical analyses. VC, AA, and CF prepared the methylation data. VC and GF developed the blood formula prediction equation. CLD and HK organized sample collection. VC, CP, CLD, and HK designed the EpiChip and organized epigenotyping. MPS, FB, CF, GCMM, AA, HK, and DB contributed to data interpretation. MPS drafted the manuscript. All authors critically reviewed and approved the final manuscript.

## Data availability statement

Restrictions apply to the availability of the data supporting the findings of this study due to third-party ownership. Genotype and phenotype data for the 4,484 female Holstein cows were generated for the purposes of bovine genetic evaluation and selection and are owned by French breeding organizations. INRAE has been authorized to use these data for research purposes; however, they are not publicly available. Access to these data may be subject to authorization from the data owners.

## Ethics and consents

Not applicable

